# Mebendazole induces concentration-dependent mortality in shell-boring polydorid parasites (*Polydora websteri*) infesting eastern oysters

**DOI:** 10.64898/2026.12.03.771259

**Authors:** Andrew A. Davinack, Belle Huynh, Sean Pugsley

## Abstract

Shell-boring polychaetes are persistent parasites of commercially important molluscs, yet few treatments have been evaluated for controlling worms once they are established within the host shell. We evaluated the anthelmintic mebendazole as a potential treatment for *Polydora websteri* infesting eastern oysters, *Crassostrea virginica*, collected from Cape Cod, Massachusetts, USA. Naturally infested oysters were individually exposed to 0, 120, 160, or 200 mg/L mebendazole for 3 h on each of 3 consecutive days. Worms expelled during treatment and those remaining within shells at the end of the experiment were recovered and assessed for viability to determine mortality for each oyster. Mebendazole produced a concentration-dependent increase in *P. websteri* mortality, with the strongest response at 200 mg/L, where pooled mortality reached 42.0% compared with 2.3% in carrier controls. Lower concentrations produced comparatively modest mortality, and a single treatment cycle did not eliminate the majority of established worms. Nevertheless, the response at 200 mg/L demonstrates that mebendazole can affect *P. websteri* despite the physical protection afforded by its shell burrow. These findings provide preliminary evidence of antiparasitic activity against *P. websteri* in eastern oysters, although the limited mortality achieved under the tested exposure regimen and the absence of comprehensive host-safety and residue assessment preclude definitive conclusions regarding therapeutic suitability.

## 1. INTRODUCTION

Shellfish aquaculture represents an increasingly important component of global food production and has undergone substantial economic expansion in recent decades, with global revenue increasing by more than USD $100 billion between 1985 and 2018 (Nor Azra et al. 2021). The continued growth of this industry is challenged by numerous biological stressors, including diseases and infestations caused by microbial pathogens and metazoan parasites, whose effects may be compounded by changing environmental conditions (Smolowitz 2024). Among the most persistent macroparasites affecting commercially valuable molluscs are shell-boring polychaetes, commonly referred to as mud-blister worms (David 2015; Simon & Sato-Okoshi 2015, David 2021, Spencer et al. 2021; Sheedy & Davinack 2025; Davinack & Williams 2026). Many of these species belong to the *Polydora*-complex, or “polydorids,” which comprises species distributed among nine closely related genera: *Polydora, Dipolydora, Tripolydora, Boccardia, Boccardiella, Caraziella, Pseudopolydora, Amphipolydora,* and *Polydorella* (Davinack & Williams 2026).

Shell-boring polydorids infest a variety of commercially important molluscs, including oysters, scallops, and abalone (Blake 1996; Simon & Sato-Okoshi 2015; Davinack & Williams 2026). Following establishment, the worms construct burrows within the host shell and adopt a largely sedentary existence, extending their palps from the burrow opening to collect suspended food particles. Continued excavation of the shell stimulates deposition of new shell material by the host, which can eventually encapsulate sediment and waste associated with the worm and produce the characteristic mud blisters from which these parasites derive their colloquial name (McDiarmid et al. 2004; Davinack & Williams 2026) (Fig. 1). Light infestations may produce few detectable effects, but increasing worm burdens can compromise shell integrity and impose energetic costs associated with shell deposition and repair, potentially reducing host growth and condition (David 2015; Williams et al. 2017). Severe outbreaks can consequently affect both the health and commercial value of affected shellfish populations (Mackin & Cauthron 1952, Spencer et al. 2021).

**Fig 1.**
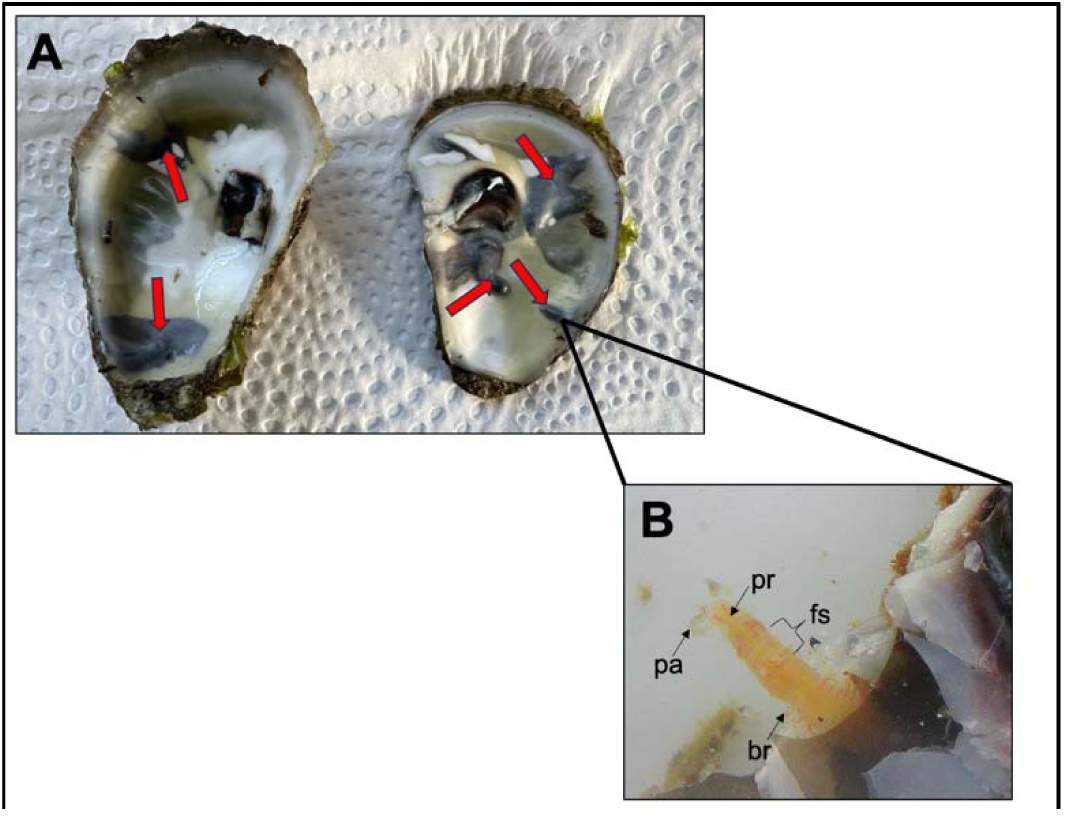
(A) Photograph of oyster shell valves showing prominent darkened mud-blisters (red arrows) caused by the boring activity of *Polydora websteri*. B. Close up photograph of the anterior region of a live *Polydora websteri* specimen emerging from its burrow after cracking of shell; pa - feeding palps the worm uses for suspension feeding, pr - prostomium or head region, fs - enlarged fifth segment characteristic of shell-boring polydorids worms, br - branchiae/gills.

Shell-boring polydorids are problematic in shellfish aquaculture across multiple geographic regions. In South Africa, for example, *Polydora hoplura* and *Boccardia proboscidea* are important pests of the Pacific oyster, *Crassostrea gigas*, and abalone, *Haliotis midae*, respectively (David & Simon 2014), while *Polydora rickettsi* is an important pest of the Tehuelche scallop, *Aequipecten tehuelchus*, in South America (Diez et al. 2013). In North America, *Polydora websteri* is particularly important and has been associated with shell infestations of commercially important molluscs along the Atlantic, Pacific, and Gulf coasts (Mackin & Cauthron 1952, Blake 1969, Rice et al. 2018, Martinelli et al. 2020, Cole et al. 2020; Tracy et al. 2024; Davinack et al. 2024). Its broad distribution and capacity to establish substantial infestations in commercially valuable shellfish make *P. websteri* an important target for the development of practical control strategies.

In the present study, we evaluated the efficacy of mebendazole against *Polydora websteri* infesting eastern oysters, *Crassostrea virginica*, from Cape Cod, Massachusetts, an important oyster-producing region of the northeastern United States. Mebendazole is a broad-spectrum anthelmintic drug widely used to treat intestinal helminth infections in humans, including those caused by *Ascaris lumbricoides, Trichuris trichiura,* and *Enterobius vermicularis* (Bennett & Guyatt 200). The drug has also attracted interest as a repurposed therapeutic agent in cancer research (Guerini et al. 2019). Its potential application against shell-boring polychaetes, however, has received comparatively little attention. Curiously, a previous study by Bilbao et al. (2011) demonstrated that mebendazole was highly effective against established *Polydora hoplura* (sister species of *P. websteri*) infestations in cultured abalone following repeated treatment, providing evidence that the drug could potentially be used to control shell-boring polychaetes in commercially important molluscs. Despite these promising results, mebendazole has received little subsequent attention as a treatment for shell-boring worms, and the potential for chemotherapeutic control of established polydorid infestations remains largely unexplored.

The objective of this study was to evaluate the concentration-dependent effects of mebendazole on mortality of *P. websteri* inhabiting the shells of eastern oysters under controlled laboratory conditions. Based on the response of *P. hoplura* reported by Bilbao et al. (2011), we hypothesized that mebendazole exposure would increase mortality of *P. websteri* and that mortality would increase with treatment concentration.

## 2. MATERIALS AND METHODS

### 2.1 Field collection protocol

Naturally infested eastern oysters (*Crassostrea virginica*) were hand-collected from a permanently submerged region of the Herring River Estuary (HRE), Cape Cod, Massachusetts, in December 2025 (Fig. 2). The HRE supports consistently high *Polydora websteri* infestation, with infestation intensity reaching its highest levels during the winter months (Sheedy & Davinack 2026). Furthermore, *P. websteri* is the only shell-boring polydorid known to infest oysters at this site year-round (Davinack et al. 2024; Sheedy & Davinack 2026). To reduce variation associated with host size, collection was restricted to oysters within a predefined shell-length range of 6.2–7.8 cm. Oysters were transported to Wheaton College Massachusetts and acclimated for 24 h in aerated aquaria containing natural seawater collected from the HRE and maintained at room temperature (∼22°C) prior to experimental exposure.

**Fig 2.**
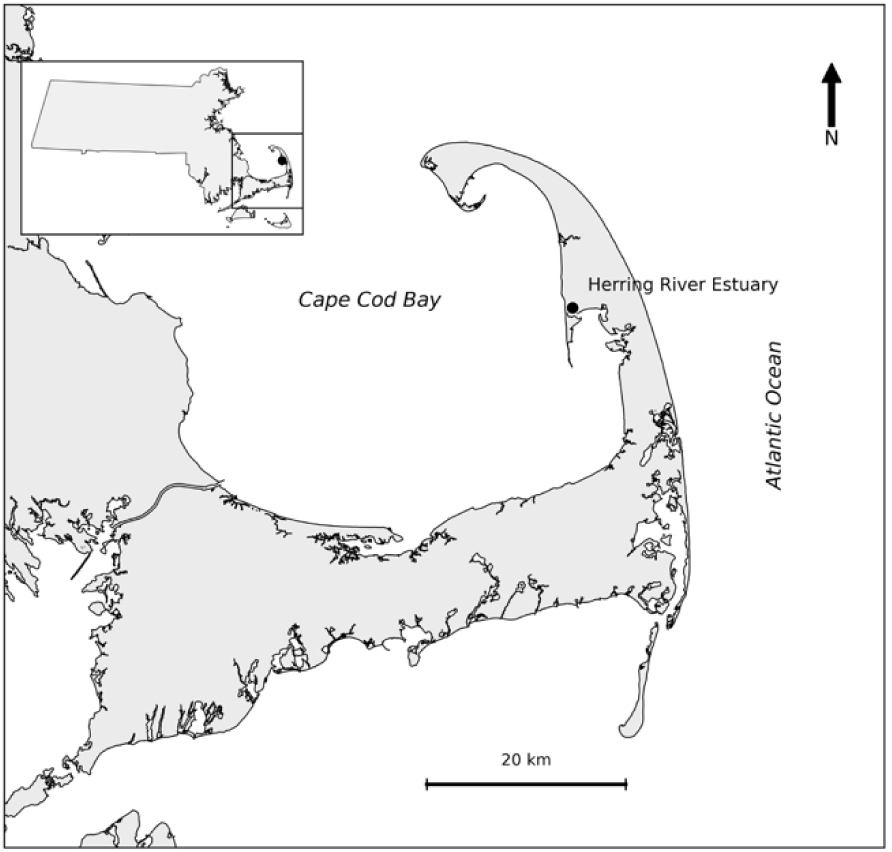
Map showing sampling locality (Herring River Estuary) where eastern oysters (*Crassostrea virginica*) were collected for this study. Inset shows the Commonwealth of Massachusetts.

### 2.2. Experimental design and mebendazole treatment

Following acclimation, oysters were assigned to one of four treatments: a carrier control (0 mg/L mebendazole) or mebendazole concentrations of 120, 160, or 200 mg/L. The maximum concentration of 200 mg/L was specifically selected to maintain comparability with Bilbao et al. (2011). Treatment baths were prepared using natural seawater collected from the Herring River Estuary, the same system from which the experimental oysters were collected. Five oysters were assigned to each treatment, resulting in 20 experimental animals. Each oyster was maintained in a separate treatment vessel throughout the experiment and constituted an independent biological replicate (n = 5 per treatment).

The mebendazole concentrations and exposure schedule were adapted from Bilbao et al. (2011), who evaluated mebendazole concentrations of 120, 160, and 200 mg/L against the shell-boring polychaete *Polydora hoplura.* Because of the limited aqueous solubility of pure mebendazole, β-cyclodextrin (Sigma Life Sciences) was included as a formulation aid to improve dispersion of the drug in seawater and was maintained at a final concentration of 1 g/L in all treatments. Analytical-grade mebendazole (TCI America) was added at 120, 160, or 200 mg per 1-L bath to achieve the respective nominal treatment concentrations. Carrier-control baths contained the same concentration of β-cyclodextrin but no mebendazole, allowing potential effects of the carrier to be distinguished from those of mebendazole. Treatment preparations were thoroughly mixed for 24 h prior to exposure to promote uniform dispersion of the compound.

Oysters were individually submerged in their respective treatment baths for 3 h on each of three consecutive days, constituting a single treatment cycle. Following each exposure, oysters were removed from the treatment baths and returned to their assigned holding conditions until the subsequent treatment. The three-consecutive-day exposure schedule followed the initial treatment cycle employed by Bilbao et al. (2011).

### 2.3. Recovery and assessment of shell-boring polychaetes

Because the number of *P. websteri* occupying an oyster shell cannot be determined accurately without destructive examination, pretreatment worm intensity was not measured directly. Instead, the fate of worms associated with each oyster was tracked throughout the experiment.

Worms emerging or becoming dislodged from their burrows during and following treatment were collected separately from each oyster’s individual vessel. Recovered worms were counted and assessed for viability based on observable movement and responsiveness to mechanical stimulation with metal probes and classified as alive or dead. Following assessment, recovered worms were removed from the experimental system to prevent subsequent double counting. Maintaining oysters in separate vessels allowed every recovered worm to be associated with a specific host.

This approach was conceptually similar to that of Bilbao et al. (2011), who counted polychaetes expelled following mebendazole exposure and subsequently determined the number of worms remaining within the shells at the completion of treatment. However, whereas Bilbao et al. reconstructed worm abundance at the replicate-tank level, the individual housing used here permitted worm abundance and treatment response to be reconstructed separately for each oyster.

### 2.4. Terminal examination and calculation of worm mortality

At the conclusion of the experimental period, each oyster was destructively examined. Shells were cracked open and carefully inspected, and *P. websteri* remaining within their burrows were manually recovered. Each recovered worm was counted and classified as alive or dead using the same viability criteria applied to worms recovered earlier in the experiment.

For each oyster, total recovered worm burden was determined by combining all worms expelled or otherwise recovered during the experiment with those recovered from the shell during terminal examination. Treatment-associated worm mortality was calculated separately for each oyster as:

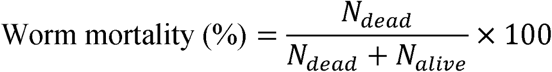

where *N*_dead_ represents the cumulative number of dead worms recovered during treatment and terminal shell examination and *N_alive_* represents the cumulative number of live worms recovered during the same periods. Thus, each oyster generated an independent estimate of worm mortality, providing five biological replicates for each treatment concentration.

### 2.5. Data analysis

Statistical analyses were conducted using individual oysters as the experimental unit. For each oyster, worm mortality was represented as the number of dead and live *Polydora websteri* recovered over the course of the experiment and during terminal shell examination. Because the response therefore consisted of binomial count data with potentially different total worm burdens among oysters, mortality was analyzed using grouped binomial generalized linear models (GLMs) with a logit link function, with the numbers of dead and surviving worms entered as the response.

To test for differences among treatment concentrations, mebendazole treatment was first modeled as a four-level categorical predictor (0, 120, 160, and 200 mg/L), with the carrier control serving as the reference level. Because modest overdispersion was detected, inferential tests and standard errors were adjusted using a quasi-binomial dispersion correction. The overall effect of treatment was assessed using an analysis of deviance with F-tests. Pairwise comparisons among treatment concentrations were conducted on the fitted model, and *P-*values were adjusted for multiple comparisons using the Holm method. Treatment effects relative to the carrier control are reported as odds ratios (OR) with 95% confidence intervals.

To evaluate whether mortality exhibited an overall concentration-dependent response, a second grouped binomial GLM was fitted with mebendazole concentration entered as a continuous predictor. Concentration was scaled in 10 mg/L increments to facilitate interpretation of the resulting odds ratio. The continuous dose-response model was compared with the model treating concentration as a categorical factor using an F-test to determine whether allowing separate responses among concentrations provided a significantly better fit than a monotonic concentration-dependent relationship.

Finally, reconstructed worm burden and mortality percentages were summarized descriptively for each treatment. All statistical significance was evaluated at α = 0.05.

## 3. RESULTS

A total of 630 worms were recovered from the 20 eastern oysters included in the experiment. Mean reconstructed worm burden was 34.2 ± 5.4 worms/oyster in the carrier control, 29.6 ± 5.0 at 120 mg/L mebendazole, 28.4 ± 4.9 at 160 mg/L, and 33.8 ± 6.6 at 200 mg/L. There were no oyster mortalities in any of the oysters by the end of the treatment.

Mebendazole exposure resulted in an overall concentration-dependent increase in *P. websteri* mortality (Fig. 3). In the carrier control, 4 of 171 worms were dead, corresponding to a pooled mortality of 2.3%. Mortality increased to 10.8% at 120 mg/L (16/148 worms), 15.5% at 160 mg/L (22/142), and 42.0% at 200 mg/L (71/169). At the individual-oyster level, mortality ranged from 0 - 7.7% in controls, 4.0 - 16.7% at 120 mg/L, 6.7 - 30.0% at 160 mg/L, and 35.3 - 57.1% at 200 mg/L. Most worms classified as dead were recovered during terminal shell examination rather than expelled during treatment. Of the 113 dead worms recorded across all treatments, 104 (92%) remained within oyster shells, whereas only nine (8.0%) were expelled. All expelled worms originated from the 200 mg/L treatment, where 62 additional worms were recovered dead during terminal examination. No live worms were expelled at any concentration (Table S1).

**Fig 3.**
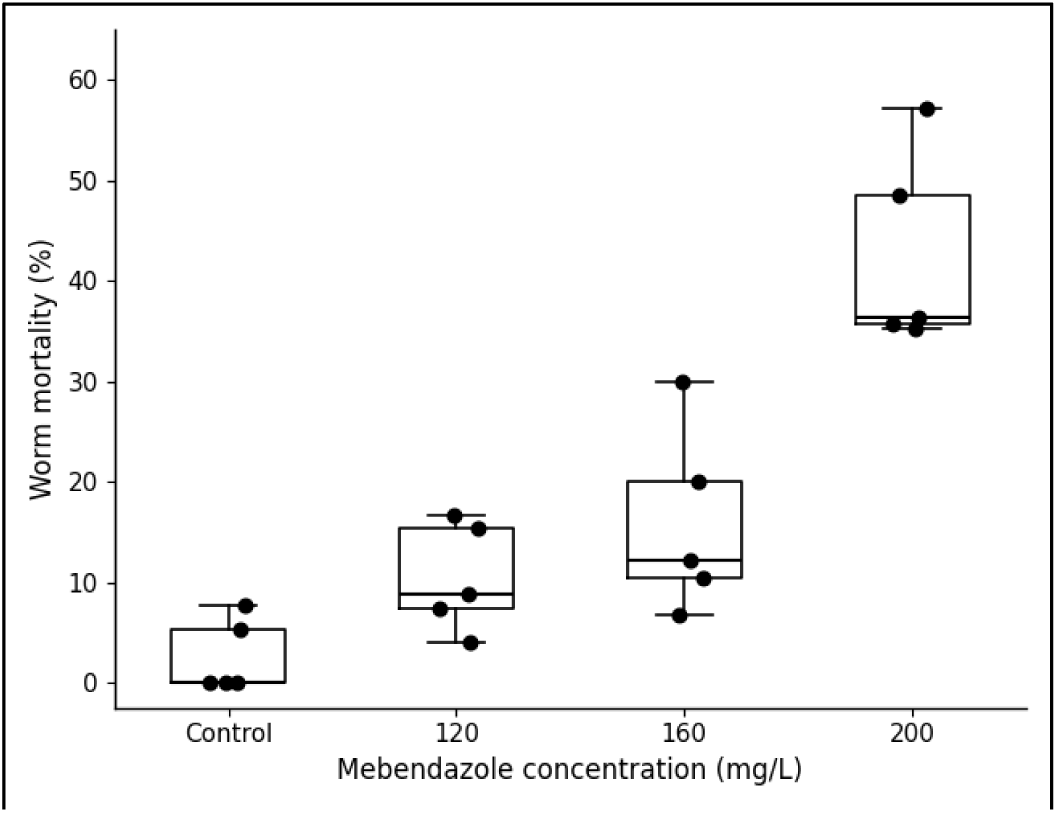
Mortality of *Polydora websteri* following exposure of naturally infested eastern oysters (*Crassostrea virginica*) to 0 (carrier control), 120, 160, or 200 mg/L mebendazole. Boxplots show the median and interquartile range, with whiskers extending to 1.5 times the interquartile range. Individual data points represent mortality measured for individual oysters (n = 5 per treatment).

A grouped binomial GLM indicated a significant effect of mebendazole treatment on worm mortality. Modest overdispersion was detected among oysters (Pearson dispersion parameter, ϕ = 1.47), and inferential statistics were adjusted accordingly. The overall treatment effect remained highly significant after this correction (*F_3,16_*= 22.96, *P <* 0.001). Relative to the carrier control, the odds of worm mortality were approximately 5.1-fold higher at 120 mg/L (OR = 5.06, 95% CI = 1.17 - 21.92), 7.7-fold higher at 160 mg/L (OR = 7.65, 95% CI = 1.83 - 31.94), and 30.2-fold higher at 200 mg/L (OR = 30.25, 95% CI = 7.77 - 117.73). Following Holm correction for multiple comparisons, mortality was significantly greater than the carrier control at 160 mg/L (adjusted *P* = 0.024) and 200 mg/L (adjusted *P* < 0.001), whereas the 120 mg/L treatment did not remain significant after correction (adjusted *P* = 0.064). Mortality at 200 mg/L was also significantly greater than mortality at both 120 mg/L (adjusted *P* < 0.001) and 160 mg/L (adjusted *P =* 0.0036). Mortality did not differ significantly between 120 and 160 mg/L (adjusted *P* = 0.346).

When mebendazole concentration was modeled as a continuous predictor, mortality increased significantly with increasing concentration (*F*_1,18_ = 26.11, *P* < 0.001). The estimated odds of mortality increased by approximately 22% for each 10 mg/L increase in mebendazole concentration (OR = 1.22, 95% CI = 1.12 - 1.32). Treating concentration as a four-level categorical factor did not significantly improve model fit relative to the continuous dose-response model (*F*_2,16_ = 2.14, *P* = 0.150), supporting an overall monotonic concentration-dependent response across the range instead.

## 4. DISCUSSION

The present study demonstrates that mebendazole can induce mortality in established *Polydora websteri* inhabiting the shells of heavily infested eastern oysters, *Crassostrea virginica*, and that the magnitude of this response increases with treatment concentration. Following a single three-day treatment cycle, pooled worm mortality increased from 2.3% in carrier controls to 10.8, 15.5, and 42.0% at 120, 160, and 200 mg/L mebendazole, respectively. Although mortality at 120 and 160 mg/L was relatively modest and did not differ significantly from one another, 200 mg/L produced the greatest mortality and was the most effective concentration tested. Importantly, these results demonstrate activity against worms that were already established within oyster shells rather than against free-living or pre-settlement stages. Nevertheless, because most worms remained alive following a single treatment cycle even at 200 mg/L, the present results should be interpreted as evidence of acute treatment efficacy rather than complete control.

These results are broadly consistent with those of Bilbao et al. (2011), whose study provided the basis for the concentrations and exposure schedule used here. Bilbao et al. (2011) exposed abalone infested with *Polydora hoplura* to 120, 160, or 200 mg/L mebendazole for 3 h on three consecutive days, but repeated this treatment cycle monthly for seven months. Following repeated exposure, efficacy approached 99% at all three concentrations. The lower mortality observed here therefore should not necessarily be interpreted as lower susceptibility of *P. websteri* to mebendazole because the present study evaluated only a single treatment cycle. Interestingly, Bilbao et al. (2011) ultimately found similar efficacy among concentrations after repeated treatment, whereas concentration strongly influenced the acute response observed here. Although 200 mg/L produced the greatest mortality during the initial treatment cycle, the survival of approximately 58% of recovered worms indicates that this regimen is insufficient for effective control of established infestations. Future studies should investigate whether higher concentrations, longer exposure durations, or repeated treatment cycles improve cumulative mortality, while also evaluating potential adverse effects on oyster health.

Other chemical approaches to controlling shell-boring polychaetes illustrate an important distinction between preventing infestation and treating worms after establishment. Simon et al. (2010), for example, evaluated the diatom-derived aldehyde 2,4-decadienal against *Boccardia proboscidea* and *Terebrasabella heterouncinata* and demonstrated concentration- and exposure-dependent effects on larval survival and development. Susceptibility varied with developmental stage, with emergent larvae generally more vulnerable than those protected within egg capsules. In contrast, the present study targeted established worms occupying burrows within the oyster shell, where physical protection can make treatment more difficult. Mebendazole may therefore have particular value as a therapeutic intervention for existing infestations, whereas treatments targeting larvae, settlement, or recruitment may be better suited to preventing new infestations. Killing established worms will not reverse existing shell damage, but it may arrest further burrow development and progression of mud-blister formation. This distinction is especially relevant for heavily infested oysters, where preventative measures alone cannot address the existing worm burden.

Mebendazole must also be considered alongside simpler nonchemical treatments. Martinelli et al. (2022) reported >95% mortality of shell-boring polychaetes in Pacific oysters following drying and freshwater-plus-drying treatments, with little associated oyster mortality, and ultimately favored drying because it provided similar efficacy while being simpler for growers to implement. Freshwater exposure may be particularly relevant for comparison with mebendazole. Tan et al. (2023) reviewed freshwater treatments for mud-blister worms, including a study by Brown (2012) who reported 20-60% mortality following 72 h of freshwater immersion when worms remained within their shell burrows. In contrast, worms removed from their shell burrows experienced 100% mortality within three days of freshwater exposure, suggesting that the shell-burrow environment may afford some protection against external treatments. It should be noted however, that when obligate symbiotic polydorids are removed from their burrows, many of them die (David 2015) and this may have confounded those results. Regardless, these findings provide a strong rationale for directly comparing mebendazole with freshwater-based treatment in *C. virginica* infested with *P. websteri*. More broadly, they demonstrate that efficacy alone cannot determine the suitability of a treatment; host tolerance, treatment duration, labor, scalability, and ease of application must also be considered.

These practical considerations are particularly important for a chemical treatment intended for oysters destined for human consumption. Use of mebendazole would require evaluation of regulatory approval, food safety, potential residues, environmental effects, and host tolerance, and consumer perception could also influence its commercial acceptability. Conversely, severe *P. websteri* infestation itself reduces marketability because mud blisters and burrows can make oysters intended for the half-shell market visually undesirable. The relevant management question is therefore whether the benefits of treating severe established infestations outweigh the regulatory and operational costs associated with chemical intervention. At present, mebendazole is best regarded as a candidate chemotherapeutic treatment rather than an immediately deployable recommendation for oyster growers. Direct comparison with nonchemical alternatives will be necessary to determine whether its efficacy provides sufficient advantage to justify its use.

Several limitations should be considered when interpreting these findings. The experiment included five oysters per treatment and evaluated a single three-day exposure cycle, so the results represent acute treatment efficacy rather than long-term control. Because oysters were naturally infested, pretreatment worm burden could not be measured nondestructively and was instead reconstructed from worms recovered during treatment and terminal shell examination. Oysters were also obtained from a single heavily infested population, limiting the generalizability of the findings. Although no oyster mortality was observed during the experiment, longer-term host responses, including growth and physiological effects, were not evaluated. Furthermore, pharmaceutical residues and depletion kinetics in oyster tissues, as well potential environmental impacts on non-target organisms, were not assessed. Finally, Bilbao et al. (2011) used Lomper®, a commercial mebendazole formulation, not currently available in the United States whereas the present study used molecular-grade mebendazole dispersed with β-cyclodextrin. Differences in formulation, dispersion, and bioavailability may therefore have contributed to differences in observed mortality. Collectively, these limitations emphasize that the present findings provide preliminary evidence of concentration-dependent antiparasitic activity in the *P. websteri*-*C. virginica* host-parasite system.

Overall, these results demonstrate significant concentration-dependent mortality of established *P. websteri* following mebendazole exposure, with 200 mg/L producing the greatest mortality among the concentrations tested. However, the survival of approximately 58% of worms at this concentration indicates that a single three-day treatment cycle is insufficient for effective control of established infestations. Future studies should investigate whether higher concentrations, longer exposure durations, or repeated treatment cycles increase cumulative mortality, while evaluating potential adverse effects on oyster health. Direct comparisons with nonchemical approaches, such as freshwater immersion and drying, would also help establish the relative effectiveness of these interventions. In closing, these findings establish a preliminary experimental basis for further investigation of mebendazole-associated mortality in the *P. websteri*-*C. virginica* host-parasite system.

## Acknowledgements

Funding for this study was provided by a MIT STREAM Grant and the Wheaton Outstanding STEM Scholars (WOSS) program. The comments of three anonymous reviewers were also highly appreciated.

---

**Table S1:** Numbers of live and dead *Polydora websteri* recovered following mebendazole exposure, categorized by recovery method and treatment concentration. Values represent pooled counts across five oysters per treatment.

| **Treatment (mg/L)** | **Expelled dead** | **Expelled alive** | **Recovered dead from shells** | **Recovered alive from shells** |
|---|---|---|---|---|
| 0 | 0 | 0 | 4 | 167 |
| 120 | 0 | 0 | 16 | 132 |
| 160 | 0 | 0 | 22 | 120 |
| 200 | 9 | 0 | 62 | 98 |

